# Immune protection against systemic infections provided by *Bacillus cereus* spore peptidoglycans

**DOI:** 10.64898/2026.12.09.772789

**Authors:** Claire Guillebon, Ambre Bigot, Danièle Hodel, Marie-Paule Nawrot-Esposito, Alexandra Brun-Barale, Mathilde Bonis, Laurent Boyer, Romain Lotte, Raymond Ruimy, Raphaël Rousset, Armel Gallet

## Abstract

*Bacillus cereus* (*Bc*) are Gram-positive, spore-forming bacteria that are ubiquitous in the environment. Some strains act as opportunistic pathogens, causing nosocomial infections. Their spores resist harsh conditions, persist in anthropized environments despite cleaning and disinfection, and are suspected of causing systemic infections, which can be fatal in immunocompromised individuals. For an infection to develop, spores must germinate and proliferate to trigger bacteremia. However, how the innate immune system detects and combats spore infections remains poorly understood. In this study, using *Drosophila melanogaster* as an *in vivo* model, we reveal that the bacterial form initiating infection critically determines the outcome of systemic *Bc* infection. We show that, despite a lower bacterial burden, spores induce a strong Imd-dependent immune response and are efficiently controlled, whereas vegetative bacteria rapidly proliferate and cause lethal infection. We demonstrate that peptidoglycan fragments released during spore germination strongly activate the Imd pathway, whereas peptidoglycans derived from vegetative *Bc* cells are less immunogenic. Importantly, germination-derived peptidoglycan was sufficient to enhance host survival when co-administered with otherwise lethal vegetative bacteria. Overall, our work reveals that the developmental states of *Bc* influence bacterial control and host survival during systemic infection.

## INTRODUCTION

*Bacillus cereus* (*Bc*) is a widespread group of environmental sporulating bacteria subdivided into at least twelve genomospecies (Carroll et al., 2020). Among this group, *Bacillus anthracis* and *Bacillus cereus sensu stricto* biovar Thuringiensis (commonly called *B. thuringiensis* or Bt) are strict pathogens targeting mammals and arthropods respectively (Ehling-Schulz et al., 2019; Slamti and Lereclus, 2026; van Frankenhuyzen, 2017). Since two decades, *Bc* has been proven to be an opportunistic pathogen implicated in intestinal diseases such as foodborne illnesses (Bonis et al., 2021; Dietrich et al., 2021), as well as in systemic bacteremia (Chevalier et al., 2026; Glasset et al., 2018; Lotte et al., 2022). This is probably largely due to the fact that *Bc* is now recognized as a pathogen and is therefore systematically investigated and identified by microbiology and clinical laboratories. Nevertheless, the spore form of *Bc* remains a major concern in hospital because spores can resist to stressful environments and persist for a long time. Indeed, the conventional methods of cleaning, disinfection and sterilization used to eliminate most microbes are not effective at destroying spores (Setlow, 2014). Hence, spores are suspected to be at the origin of most systemic nosocomial infections due to contaminated hands, materials and devices (Lotte et al., 2022; Sasahara et al., 2016).

The first defense against the invading pathogens is the innate immune response, which can detect specific motifs released by harmful bacteria. Those motifs are called PAMP (<u>P</u>athogen-<u>A</u>ssociated <u>M</u>olecular <u>P</u>attern) and are recognized by specialized receptors call PRR (<u>P</u>attern <u>R</u>ecognition <u>R</u>eceptor) (Pradeu et al., 2024). Fragments of peptidoglycan (PGN), composing the bacterial cell wall, are PAMP. PGN is made of polymers of muropeptides, consisting of N-acetylglucosamine (NAG) -N-acetylmuramic acid (NAM) disaccharide linked to a peptide stem (with amino-acid number varying from 1 to 5) attached to the NAM. The peptide stems are required to crosslink two adjacent glycan strands to ultimately form a mesh-like structure surrounding the bacterium. The main difference between Gram positive and Gram negative PGN composition is the third amino acid of the peptide stem: Gram positive bacteria generally possess a Lysine (Lys-type PGN), while Gram negative bacteria generally possess a diaminopimelic acid (DAP-type PGN) (Anderson et al., 2025; Johnson et al., 2013). During cell division or PGN recycling, PGN fragments of different sizes can be released ranging from muropeptide monomers to polymers (Patel et al., 2021). The host innate immune response to PGN fragments has been extensively studied in the well-established model *Drosophila melanogaster* (Buchon et al., 2014; Panayidou et al., 2014; Westlake et al., 2024).

Like mammals, two branches of the innate immunity are at play in *Drosophila*: the cellular and the humoral immunity. Cellular immunity relies on circulating cells, the hemocytes. Among them, plasmatocytes, which are the majority, behave as macrophage-like cells but can also produce cytokines and antimicrobial peptides (AMPs) in response to pathogenic bacteria (Westlake et al., 2024). The humoral innate immunity is mediated by the abdominal fat body, which is capable of detecting circulating PAMPs and, in response, producing and releasing AMPs into the hemolymph. The Toll pathway (similar to the TLR pathway in mammals) is activated in response to Lys-type PGN released by Gram-positive bacteria while the Imd pathway (similar to the TNFα pathway in mammals) is activated by DAP-type PGN released by Gram-negative bacteria (Buchon et al., 2014; Westlake et al., 2024). Downstream of these two pathways, NF-κB like transcription factors activate the expression of effectors including AMPs, which display strong antibacterial activities (Hanson and Lemaitre, 2020). The activation of the Toll receptor by Lys-Type PGN is indirect. It involves the recognition of circulating PGN fragments by secreted PRRs, such as PGRP (<u>P</u>eptido<u>g</u>lycan <u>R</u>ecognition <u>P</u>rotein) -SA and -SD followed by a proteases cascade ultimately leading to the binding of the activated cytokine-like Spätzle to Toll. In contrast, the Imd pathway is activated by the direct binding of DAP-type PGN fragments to either transmembrane PGRP-LC or intracellular PGRP-LE (Lu et al., 2020; Royet et al., 2011).

Although *Bc* bacteria are Gram-positive, their PGN resembles that of Gram-negative bacteria, as it is of the DAP type. It has long been observed that infection by vegetative bacteria of the *Bacillus* genus (including the *Bc* group) led to activation of the Imd pathway, albeit to a lesser extent than Gram-negative bacteria (Attieh et al., 2020; Basset et al., 2000; Leulier et al., 2003; Stenbak et al., 2004). After penetrating into the body, vegetative cells can immediately proliferate and produce virulent factors, potentially overwhelming the innate immune response. In contrast, spores have first to germinate once in the internal milieu before entering vegetative and proliferative phases. However, to our knowledge, no *in vivo* study has been conducted to characterize the host’s humoral immune response upon systemic infection by spores, which is yet the most common form in the environment. We decided to tackle this gap using *Drosophila melanogaster* and by comparing the immune response upon systemic infection caused either by spores or by vegetative bacteria.

We demonstrated here that upon systemic infection, spores germinate and proliferate into the internal milieu of *Drosophila* but the bacterial load is controlled by the host. Although we observed activation of both Toll and Imd innate immune pathways, only the Imd pathway is required for host survival. Conversely, after infection by vegetative cells, bacterial load is rising rapidly and the Imd signaling pathway is less efficiently induced, leading to the death of the host in less than 24hours. We further uncovered that PGN fragments released during the first steps of spore germination efficiently activate the Imd innate immune pathway. Conversely, we observed that PGN fragments from vegetative cells are only poor inducer of the Imd pathway. Together, our data strongly suggest that the duration of germination, combined with the nature of the released PGN fragments, allows the host to mount an efficient immune response, thereby favoring its survival.

## RESULTAS

### Different survival outcomes upon systemic infection by *Bc* vegetative cells or spores

To assess the survival outcomes of adult *Drosophila* infected by either spores or vegetative cells, we selected a wide range of *Bc* strains, including the *Bc* reference strain ATCC 14579, an agricultural strain (SA-11), a probiotic strain (*B. bactisubtil*), and various clinical strains (Table S1). We also included as controls two non-sporulating species, the Gram-positive *Enterococcus faecalis* (*E. faecalis*) and Gram-negative *Pectobacterium carotovorum* (*Ecc15*) as well as the harmless spore-forming strain *Bacillus subtilis* 168, which belongs to the *Bacillus subtilis* group.

First of all, to be able to accurately compare the fate of both bacteria and the host upon systemic infection, we calibrated the amount of bacteria present inside the fly immediately after pricking with different doses for all the strains we used (see Materials & Methods and S1 Fig). This allowed us to inoculate each strain with defined amounts of Colony-Forming Units (CFU), whether they are vegetative cells or spores. Host mortality was then assessed using bacterial quantities ranging from 10 to 1 CFU per Wild Type (WT) *Drosophila* for the vegetative cells and from 1000 to 1 for the spores, which correspond for each form to lethal quantities for the highest ones and to ineffective quantities for the lower ones (Fig 1). Notably, mortality following systemic infection with *Bc* spores or vegetative forms was dose dependent.

**Figure 1.**
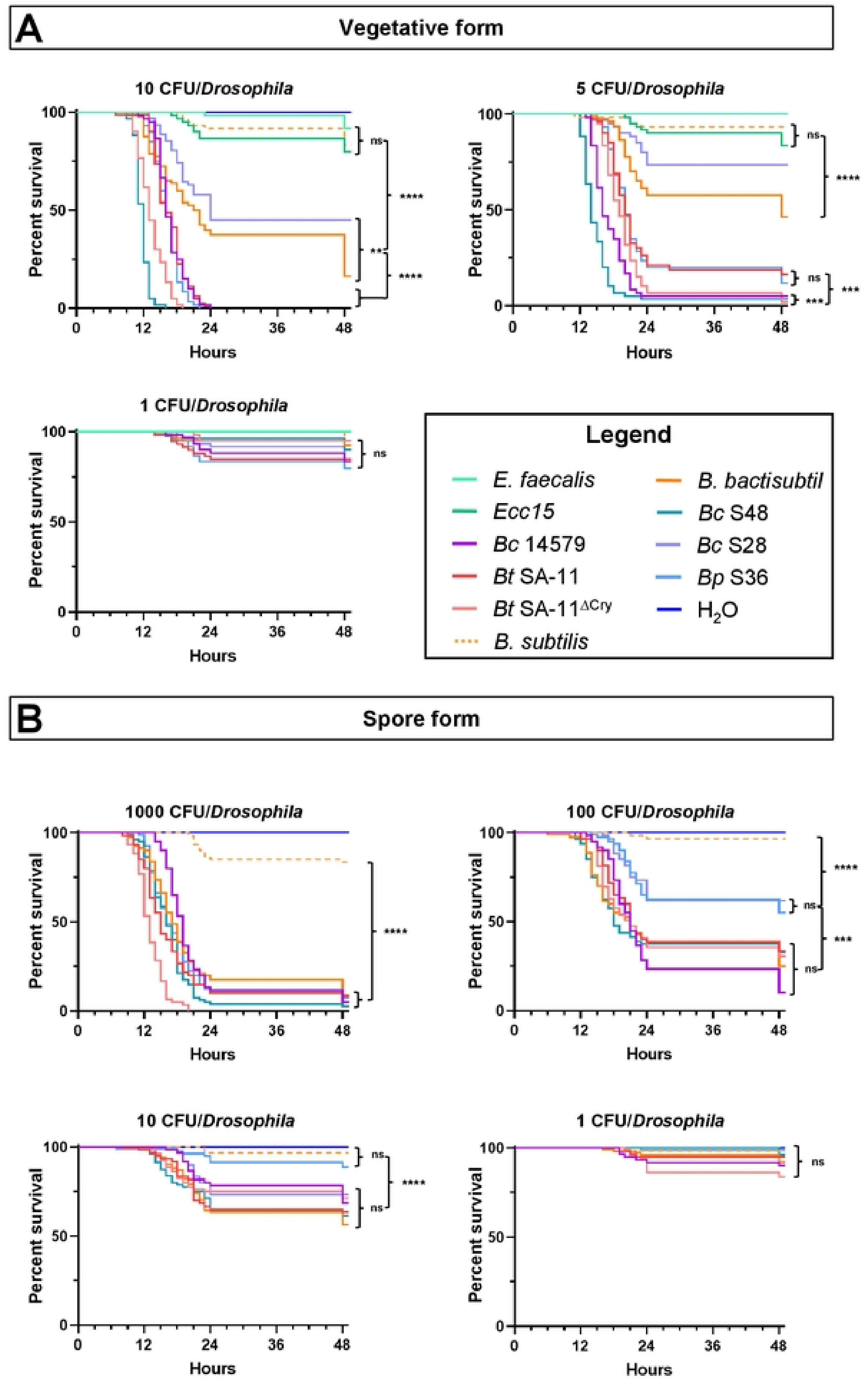
Effect of systemic infection with *Bacillus cereus* on the survival of WT *Canton S Drosophila melanogaster*. **A**) Survival curves of flies pricked with vegetative form of *Bacillus* and with two non-sporulating control strains (*E. faecalis* and *Ecc15*). **B**) Survival curves of flies pricked with *Bacillus* spores. Flies were injected with 1 to 10 CFUs for vegetative cells and with 1 to 1000 CFUs of spores before being incubated at 25°C. These doses correspond to the optimal lethality range for each form. Mortality was monitored for 48 hours with a minimum of 3 independent replicates of 20 flies per condition. P-values for comparisons of survival curves were calculated using the Gehan-Breslow-Wilcoxon test. Asterisks indicate a statistically significant difference between bacterial loads: ****p < 0.0001, ***p < 0.001. **p < 0.01, *p < 0.05.

By analyzing the host mortality curves upon infection by vegetative forms, it was possible to distinguish three mortality groups (Fig 1A, 10 CFU). Indeed, the three controls, *E. faecalis*, *Ecc15*, and *B. subtilis*, induced very low mortality, i.e. less than 15% within 24 hours. A second group, comprising the probiotic *B. bactisubtil* and the clinical strain *Bc* S28 that caused non-fatal septicemia in a newborn (Chevalier et al., 2026), exhibited intermediate mortality, ranging from 50% to 75% within 24 hours. Finally, the last group contained all the remaining *Bc* strains, and the mortality induced by this group led to 100% mortality in less than 24 hours. Within this last group, the pesticide strain *Bt* SA-11*^ΔCry^* cured of plasmids encoding Cry toxin genes (Hachfi et al., 2024) and the clinical strain *Bc* S48 that led to the death of a newborn (Chevalier et al., 2026) were the most aggressive strains, killing all flies in less than 19 hours and 16 hours respectively.

Importantly, spore infections consistently resulted in lower mortality than vegetative form infections, even at high amounts of bacteria. This is well illustrated when comparing lethality at the dose of 10 CFU for all *Bc* strains, where a higher host mortality was induced by vegetative bacteria than by spores (compare Fig 1A and B). Indeed, mortality was less than 50% for the spore forms, while mortality was greater than 50% for the vegetative form. This is also evidenced upon systemic infection with 10^3^ spores/*Drosophila* still resulting in less than 100% of mortality within 24 hours (with the exception of the *Bt* SA-11*^ΔCry^* strain) compared to lethal infection with 10 *Bacillus* vegetative cells.

*Bc* spore-induced mortality caused by 10^1^ CFU could be divided into two distinct groups (Fig 1B). The spore-forming control strain *B. subtilis*, and the non-lethal clinical strain *Bp* S36 (Chevalier et al., 2026) showed very low mortality. On the other hand, all other *Bc* strains showed mortality rates ranging from 20% to 40%. Upon infection by 100 CFU, three groups of mortality could be distinguished at 48 hours, *B. subtilis* still being harmless, *Bc* S28 and *Bp* S36 inducing between 38 and 46% of mortality respectively and the remaining *Bc* strains inducing more than 70% of mortality.

Finally, because host genetic background could also influence the host immune response and consequently alter the outcome of infections, we compared the WT Canton S *Drosophila* line, which we used in this study, to the isogenic *w^1118^* line, which is commonly used in studies of immunity (S2 Fig). No obvious difference in infection outcomes was observed. Collectively, our findings show that bacterial form initiating the infection contributes to the differential host outcome.

### Evolution of bacterial load over time during a systemic *Bc* infection

The difference in mortality observed between spores and vegetative forms of *Bc* could be explained, at least partially, by the fate of bacteria once inside the body. Indeed, the high mortality observed with vegetative forms could be linked to the proliferation of the pathogen. We verified this hypothesis by quantifying the bacterial load over time post-infection using the discriminating dose of 10 CFU of bacteria.

During systemic infection with the vegetative form, the bacterial load gradually increased over time for all *Bc* strains tested (by at least a factor of ten between 0 and 8 hours) reaching more or less 1000 CFU per fly (Fig 2A and S3 Fig). We were unable to assess the bacterial load later, either because of the death of the flies or because there were too few of them still alive (Fig1A). However, the *Bc* S28 strain exhibited a slightly different behavior compared to the other *Bc* strains. Indeed, during bacterial load quantification, two subpopulations of *Drosophila* emerged at 8 hours: 57% of *Drosophila* exhibited a low bacterial load (less than 30 CFU/fly), while 43% of *Drosophila* exhibited a bacterial load comprised between 100 and 1000 CFU/fly (Fig 2A and S3C Fig). Interestingly, this bacterial strain exhibited the lowest mortality rate among all the *Bc* strains tested (with a mortality rate of approximately 60% at 24 hours, Fig1A). These observations suggest that the bacterial load measured 8 hours post-infection may predict the fly’s outcome, i.e. death *vs* survival as previously suggested for other “moderate” pathogens that only kill a fraction of the infected individuals (Duneau et al., 2017). The bacterial load of *Ecc15* and *B. subtilis*, two strains we used as controls and that did not induced mortality (Fig1A), slightly or never increased over time respectively (Fig 2A and see also S3 Fig for an easier comparison at the same scale), suggesting that the host defenses preclude bacterial proliferation (see below). Surprisingly, with the last control species, *E. faecalis,* found fully harmless, a large number of individuals had an increased bacterial load 8 hours post-infection (Fig 2A and S3 Fig). This result is consistent with previous data indicating that the systemic bacterial load of certain strains of *E. faecalis* can be controlled by the host, resulting in a persistent, asymptomatic infection (Duneau et al., 2017; Menon et al., 2025; Ramirez-Corona et al., 2022; Ryckebusch et al., 2025).

**Figure 2.**
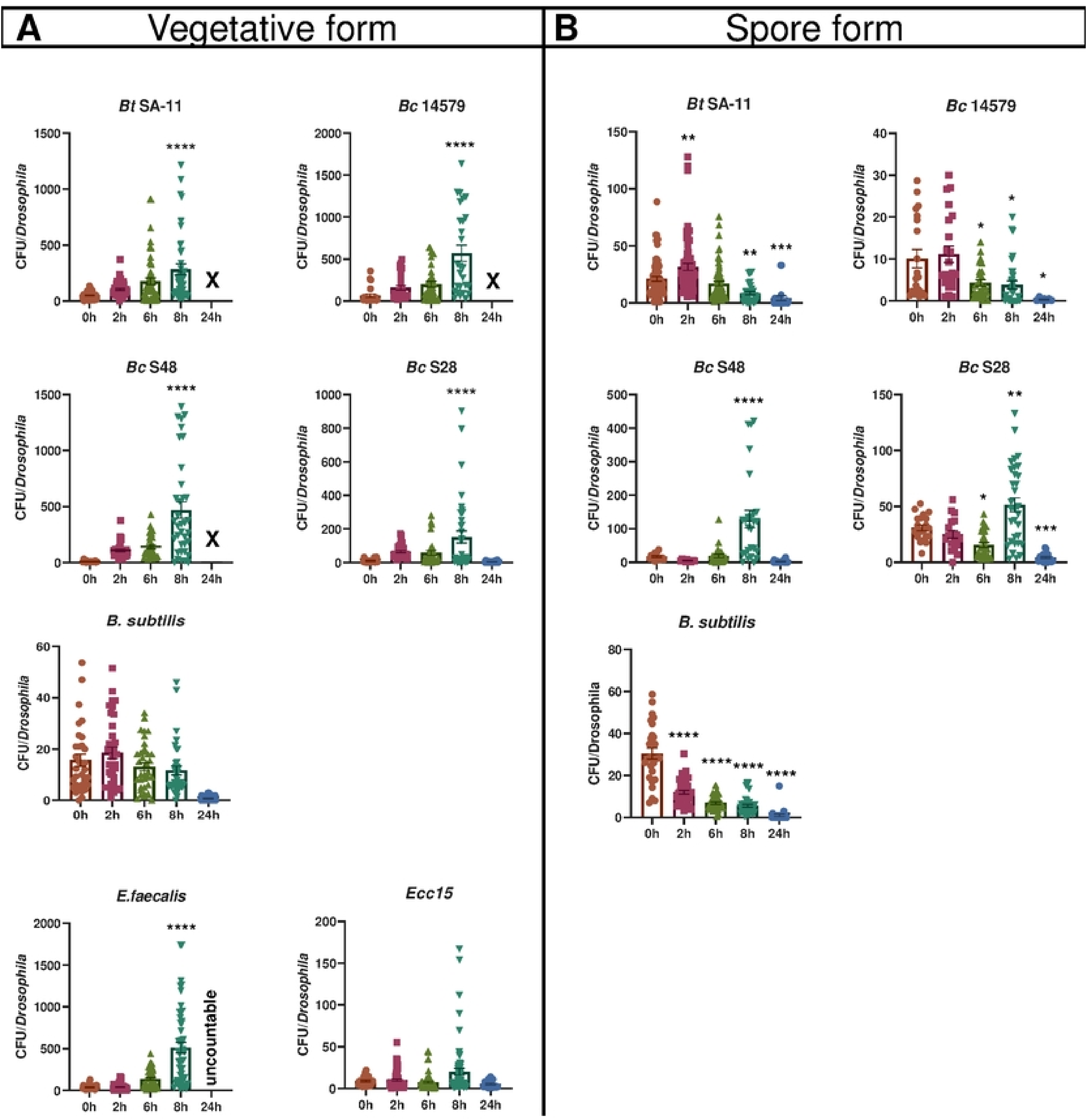
Evolution of the bacterial load per fly over time after systemic infection with vegetative bacteria (**A**) or spores (**B**). Each point indicates one technical replicate. n>20 excepted when bacteria killed flies. At least 6 independent experiments were performed. Error bars represent the standard error to the mean (SEM). One-way ANOVA and multiple comparisons statistical tests were applied. Asterisks indicate a statistically significant difference between bacterial loads: ****p < 0.0001, ***p < 0.001. **p < 0.01, *p < 0.05.

Upon infection with spores at the same dose (10 CFU/fly), the bacterial load was much lower, and bacteria were nearly undetectable in the host 24 hours post-infection, regardless of the strain (Fig 2B and S3 Fig). Notably, *Bt* SA-11 and the two clinical strains *Bc* S28 and *Bc* S48 displayed a bacterial growth phase at 2 hours (*Bt* SA-11) and 8 hours (*Bc* S28 and S48) post-injection before entering the decline phase (Fig 2B and S3 Fig). These observations indicate that spores initially germinate and proliferate before their elimination. Note that the number of individuals analyzed was reduced at 24 hours owing to observed mortality (Fig1B). Overall, these results support that spore-derived infections are more efficiently controlled than vegetative cell infections, enhancing host survival.

### Induction of the innate immune response by the spore or vegetative forms of *Bc*

Because host survival during infection relies, at least in part, on the balance between microbial proliferation and the effectiveness of host defenses, we investigated the innate immune response elicited by infection with either spores or vegetative cells. We first used fluorescent reporter *Drosophila* lines to monitor activation of the Toll (*Drs-GFP*) and Imd (*DptA-RFP*) pathways, based on the induction of the antimicrobial peptide-encoding genes *Drosomycin* (*Drs*) and *Diptericin A* (*DptA*), respectively (S4A Fig). We measured the fluorescence intensity at 4, 24 and 48 hours post-infection with different bacterial doses ranged from 10 to 1000 CFU/fly, when fly survival permitted (see Fig 1). However, as 100% of mortality occurred 24 hours post-infection with 10 CFU/fly of vegetative cells for most *Bc* strains, we decided to also examine the activation of the immune response after infection with 5 CFU/fly of *Bc* vegetative cells (see Fig 1). As expected using vegetative cells, the Toll and Imd pathways were preferentially activated by the Gram-positive *E. faecalis* and the Gram-negative *Ecc15* bacteria, respectively (Fig 3A and S5A Fig). Notably, *Ecc15* induced both pathways as previously stated (Chowdhury et al., 2019; Iatsenko et al., 2016; Leone et al., 2008; Leulier et al., 2003; Ryckebusch et al., 2025; Stenbak et al., 2004; Tanji et al., 2007), though Imd pathway activation required lower amounts of bacteria. The vegetative cells of the spore-forming *B. subtilis* or *Bc* appeared to activate both immune pathways (Fig 3B and S5A Fig), confirming previous observations with a different *B. subtilis* strain (Vaz et al., 2019). Unfortunately, even when injecting 5 CFU/*Drosophila*, mortality induced by *Bc* ATCC 14579 vegetative cells was very high and we were facing difficulties to increase the number of individuals observed. Regarding spore infection, whatever the strain used, activation of both immune pathways was observed (Fig 3B and S5A Fig). Noteworthy, the Imd pathway appeared more sensitive to spore infection than the Toll pathway, as 10 spores were sufficient to trigger Imd activation, while 100 spores were required to detect Toll activation.

**Figure 3.**
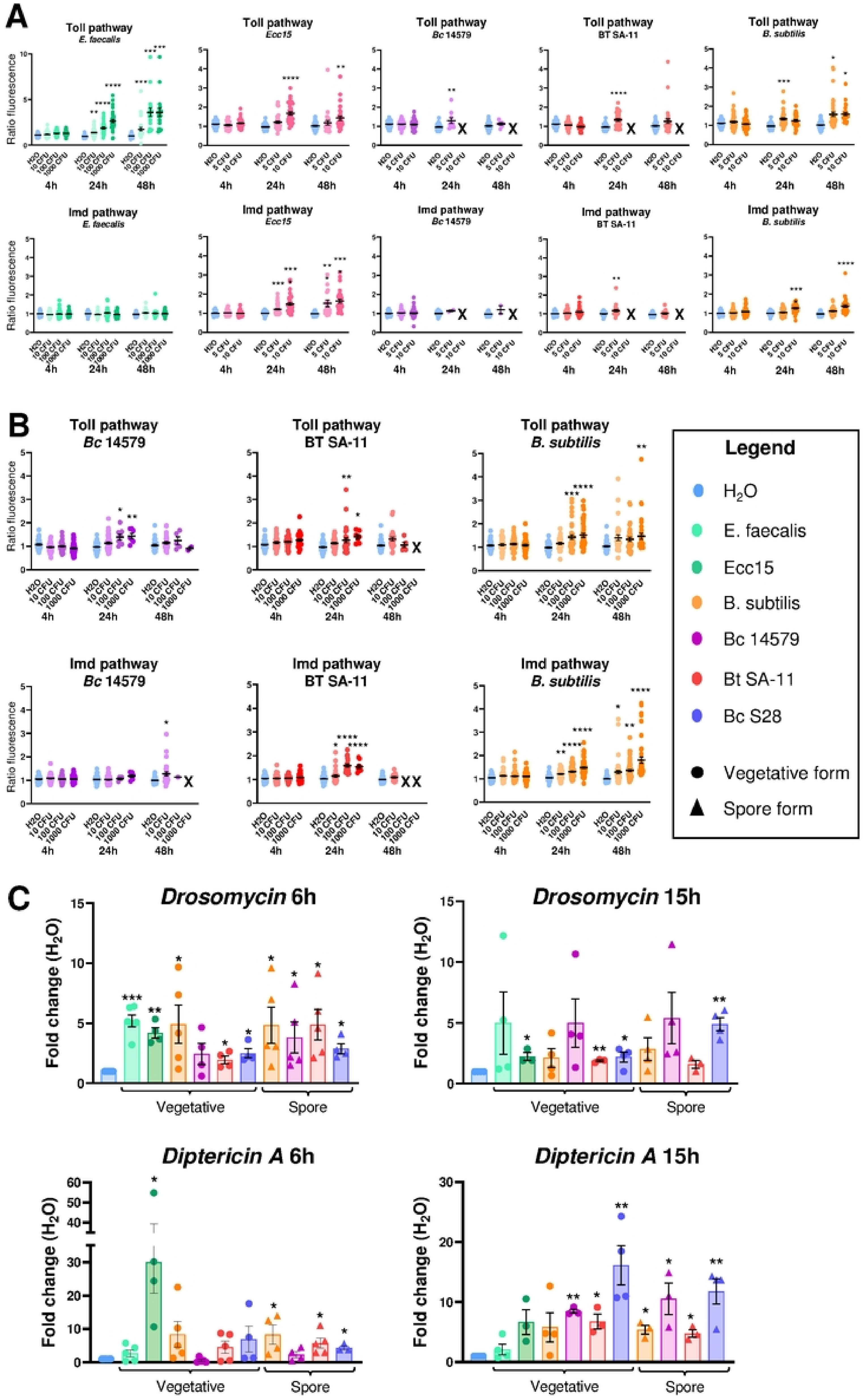
Activation of the immune response following infection with different doses of vegetative cells (**A**) or spores (**B**) of *Bacillus*. The non-sporulating control strains (*E. faecalis* and *Ecc15*) are also present in (A). Fluorescence intensity is measured at 4h, 24h and 48h after systemic infection of flies carrying the Toll *Drs-GFP* reporter or the Imd *DptA-RFP* reporter. Each circle represent represents one fly. **C**) Expression of two antimicrobial peptide genes (*Diptericin A* and *Drosomycin*) at 6 or 15 hours post-infection with 10 CFUs of vegetative cells (circle) or 10 CFUs of spores (triangle) of the bacteria. One-way ANOVA and multiple comparisons statistical tests were applied for the experiment with the fluorescent rapporteur. A non-parametric t-test was used for the RT-qPCR data. Asterisks indicate a statistically significant difference between bacterial loads: ****p < 0.0001, ***p < 0.001. **p < 0.01, *p < 0.05.

Since measuring the fluorescence of an *in vivo* reporter is more qualitative than quantitative, we then performed RT-qPCR to assess the expression of several genes encoding AMPs in dissected abdominal fat body, which is the source of the systemic humoral immune response. RT-qPCR analyses also allow to detect the onset of pathway activation earlier than with the *in vivo* fluorescent reporters that require translation of the fluorescent proteins. RT-qPCR were performed at 6 and 15 hours post-pricking with 10 CFU/*Drosophila*, knowing that the median mortality time following infection with the vegetative form of *Bc* was around 16 hours. At 6 hours, *E. faecalis* and *Ecc15* strongly activated the Toll and Imd pathways, respectively. Again, *E. faecalis* exclusively activated the Toll pathway while *Ecc15* activated both (Fig 3C). All the *Bacillus* strains, whether vegetative cells or spores, activated both the Toll and the Imd pathways at 6 and/or 15 hours (Fig 3C). We also monitored two others *AMP* genes: *Attacin D* known to be regulated by both Imd and Toll pathways and *Defensin* mainly under the control of the Toll pathway (Meng et al., 1999; Morris et al., 2016). *Attacin D* was induced both at 6 hours and 15 hours by our different strains and forms while *Defensin* was never significantly induced by any of our bacteria (S5B Fig).

To accurately compare the immune responses elicited by vegetative cells and spores, we then compared the Imd pathway activation by analyzing *DptA* expression induced by *Bacillus* infection after normalization to the bacterial load in each fly (Fig 2). Table 1 confirms that, although the quantity of bacteria injected initially was identical for both spore and vegetative forms for a given strain, the fate of the bacteria in the body differs. At 6 hours post-injection of 10 CFU/*Drosophila*, there was a sharp increase in bacterial load for the vegetative forms, while no change in bacterial load was observed for the spores. Indeed, there was an average of 145 CFU at 6 hours post-injection with the vegetative forms of *Bc* and an average of 12 CFU for the spore forms. Despite this difference in bacterial load, the immune response exhibited comparable activation levels for both forms of *Bc* (Table 1). This comparative analysis therefore shows that spores activated the immune response more strongly than the vegetative form.

Taken together, our data show that vegetative forms of *Bc* induce only a weak immune response despite the high bacterial load. In contrast, ten times fewer spores are sufficient to trigger an immune response that likely contributes to controlling bacterial proliferation and promoting fly survival.

### The Imd pathway is required to combat *Bc* infection

We then wondered which immune pathway participated to the control of bacterial load and fly survival. We used *PGRP*-*LC^Δ5^* and *PGRP-LE^E122^* mutants, which are homozygous viable null allele for the transmembrane and the intracellular receptors of the Imd pathway, respectively. PGRP-LC detects PGNs circulating in the hemolymph, whereas PGRP-LE detects intracellular small PGN fragments (Kaneko et al., 2006). We also used the *Rel^E20^* homozygous viable mutant for the NF-kB factor Relish, acting downstream of the Imd pathway (Hedengren et al., 1999). For the Toll pathway, we used the *MyD88^KG03447^* homozygous viable mutant. MyD88 is a key protein in the signaling cascade associated with the Toll receptor (Horng and Medzhitov, 2001; Tauszig-Delamasure et al., 2002). We first conducted survival assays using these mutant lines and compared their survival rates with those of WT *Drosophila*. As previously described, the Imd mutants *PGRP*-*LC^Δ5^*, *PGRP-LE^E122^* and *Rel^E20^* were more susceptible to infection by *Ecc15* than WT flies (Ryckebusch et al., 2025), especially the *PGRP-LC^Δ5^* mutant (Fig 4A). Strikingly, the *Myd88* mutant was not more susceptible than WT to *E. faecalis*, even if it contains Lys-type PGN. However, this fits with our previous results in Figs 1A and 2A showing that *E. faecalis* was harmless and could proliferate inside the fly without being detrimental. In fly infected with *Bc* 14579 vegetative cells or spores, we observed increased mortality with the different Imd pathway mutants compared to WT or to the mutant for the Toll component MyD88 (Fig 4A).

**Figure 4.**
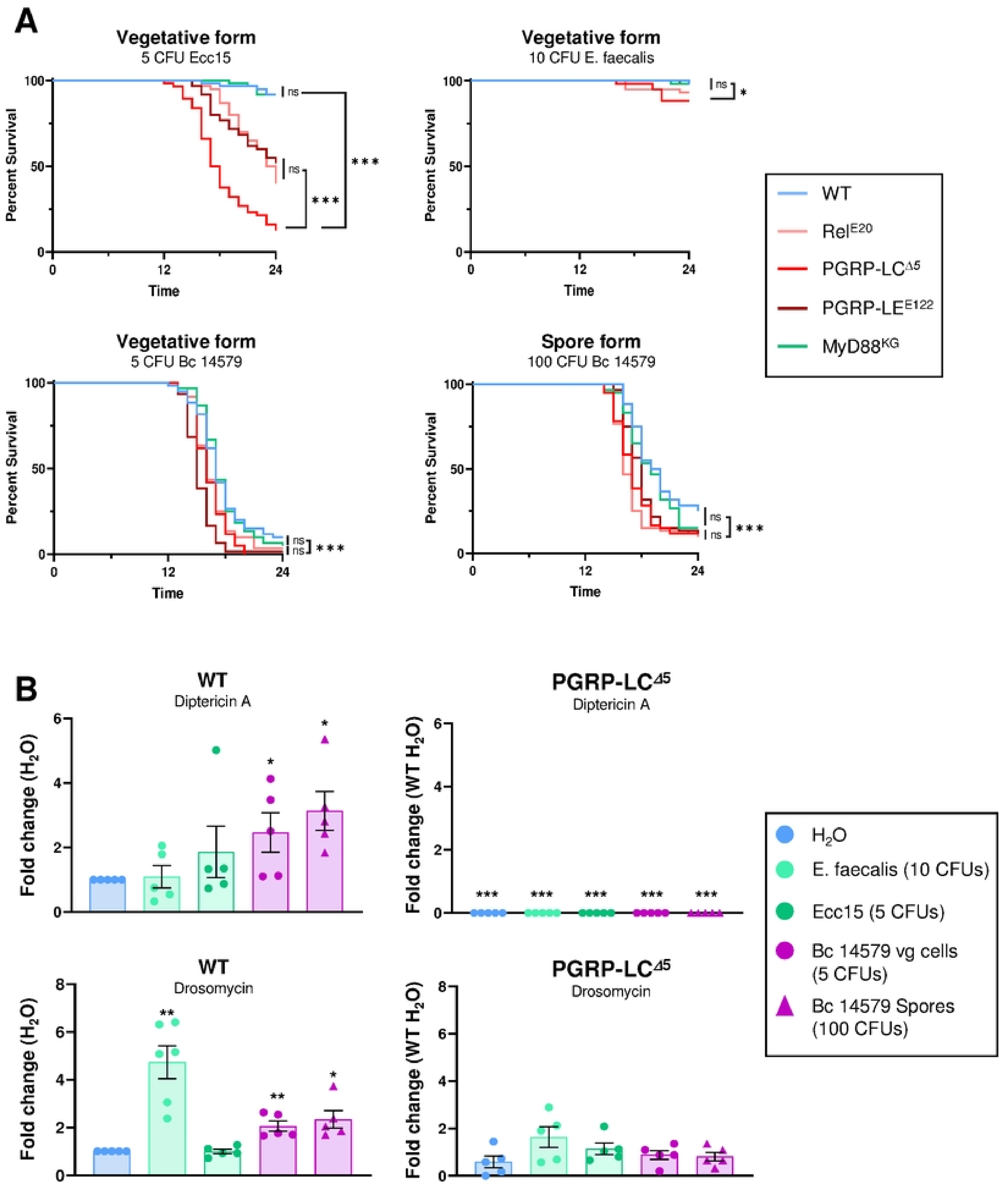
Effect of systemic *Bacillus cereus* infection on the survival of Imd deficient flies (*Rel^E20^*, *PGRP-LC^Δ5^* and *PGRP-LE^112^*) and Toll deficient flies (*MyD88^KG^*). **A)** Survival curves following systemic infection with 5 CFUs of *Bc* 14579 vegetative cells, 100 CFUs of *Bc* 14579 spores, 5 CFUs of *Ecc15* or 10 CFUs of *E faecalis*. Three replicates were performed for each condition, with a total of 60 individuals. **B**) Expression *Diptericin A* and *Drosomycin* 6 hours after infection in either WT or *PGRP-LC^Δ5^* mutant *Drosophila*. Gene expression was evaluated following infection with the vegetative (circle) or spore (triangle) form of *Bc*. P-values for comparisons of survival curves were calculated using the Gehan-Breslow-Wilcoxon test. A non-parametric t-test was used for the RT-qPCR data. Asterisks indicate a statistically significant difference between bacterial loads: ***p < 0.001. **p < 0.01, *p < 0.05.

We then examined the expression of *DptA* and *Drs* in the abdominal fat body 6 hours post-infection. Our results showed an absence of the *DptA* expression in *PGRP-LC^Δ5^* mutant flies whatever the bacterium and the form used (Fig 4B). Noteworthy, *Drs* induction was impaired in *PGRP-LC^Δ5^* mutant flies infected with *Bc* 14579 compared to WT and was weaker upon infection with the Gram-positive *E. faecalis* (Fig 4B), demonstrating the involvement of the Imd pathway in *Drs* induction. Taken together, our results underscore the importance of the Imd pathway, but not the Toll pathway, in response to *Bc* infection, whether caused by the vegetative or spore form.

### Spore germination releases immunogenic PGN fragments

We further investigated why spore infection induced a better immune response than vegetative cells (Fig 3 and Table 1). As PGN are the main elicitor of immune response, we first purified PGN fragments released during spore germination. Several layers surround the spore core. Among these layers, the cortex is the outermost and thickest layer of PGN, which is degraded during germination. The thinner inner layer of PGN, named germ cell wall, is not hydrolyzed during germination and will serve as a foundation for the growth of the future vegetative cell membrane (Popham and Bernhards, 2015). During germination, specific latent cortex-lytic enzymes are activated, releasing PGN fragments into the spore environment (Christie and Setlow, 2020). In order to specifically collect PGN fragments resulting from cortex hydrolysis, we set up a protocol to synchronize the germination of *Bc* spores (see Material and Methods and S6A-C Fig). The experiments were conducted on two *Bc* strains: the reference strain *Bc* ATCC 14579 and *Bt* SA-11*^Δcry^*. This latter was used instead of *Bt* SA-11 because it lacks the plasmids encoding the Cry toxins, and therefore, there is no crystal of Cry toxins associated with the spore, which could have impeded the experiments (Hachfi et al., 2024). Germination exudates were collected at 0h, 1h, 2h, and 3h post-addition of germinants. Ten ng of exudates, which were free of spores (see Material and Methods and S6D Fig), were nanoinjected into *DptA-RFP Drosophila*. Interestingly, spore exudates activated the Imd pathway (Fig 5A and S7A Fig). To confirm that indeed PGN fragments present in spore exudates were responsible for activating the immune response, we treated them with Mutanolysin, which is a mix of 3 enzymes: the lytic enzymes N-acetylmuramidase M1 and M2, and the proteolytic enzyme N-Acetylmuramyl-L-alanine amidase. Both actions result in the digestion of the PGN into several small fragments known to abolish the immunogenicity of PGN fragments in both mammals and *Drosophila* (Janusz et al., 1986; Leulier et al., 2003; Lichtman et al., 1992; Stenbak et al., 2004; Zaidman-Rémy et al., 2006). After this enzymatic treatment, exudates were no more immunogenic, consistently with the absence of Imd pathway activation (Fig 5B and S7A Fig). RT-qPCR analyses confirmed that germination exudates collected 3 hours post-germination strongly activated the Imd pathway in a dose dependent-manner (Fig 5C and S7B-C Fig). As expected, *DptA* activation by PGN fragments present in exudates was dependent of the Imd pathway as no more activation was detectable in *PGRP-LC^Δ5^* mutant flies (Fig 5D).

**Figure 5.**
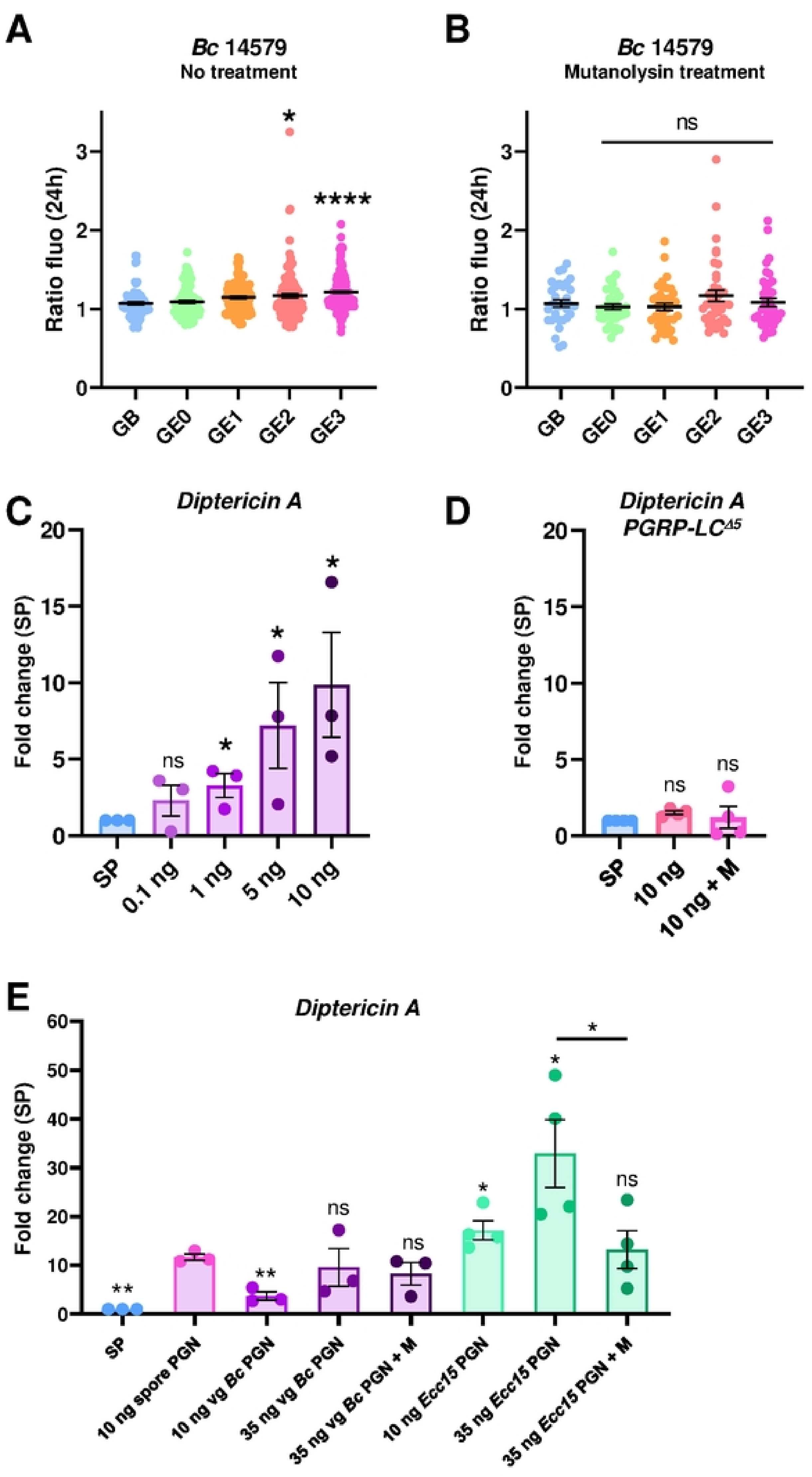
Activation of the immune response by PGNs extract from spore exudates or from membranes of vegetative bacteria. Germination is initiated by adding germinants (GE0) to the germination buffer (GB) containing dormant spores. Exudates are then collected 1, 2, and 3 hours (GE1, GE2, and GE3, respectively) post addition of germinants. **A** and **B**) Monitoring of fluorescence intensity in *DptA-RFP* flies, 24 h after injection of spore exudates from *Bc* 14579 treated (B) or not (A) with Mutanolysin. Each circle represents one fly. **C)** Dose-response of *DptA* expression 6 h after nanoinjections of various amounts of *Bc* 14579 spore exudates. Dilutions were prepared from GE3. **D**) *DptA* expression in *PGRP-LC^Δ5^* mutant flies nanoinjected with 10 ng of spore PGN fragments treated or not by Mutanolysin (M). **E**) Comparison of *DptA* expression 6 h after injection of PGN fragments prepared from *Bc* 14579 spore exudates or from membranes of *Ecc15* or *Bc* 14579 vegetative (vg) bacteria. PGNs are either treated or not treated with Mutanolysin (M). SP: Physiologic Serum. One-way ANOVA and multiple comparisons statistical tests were applied for the experiment with the fluorescent rapporteur. A non-parametric t-test was used for the RT-qPCR data using the condition with 10 ng of spore PGN as reference. Asterisks indicate a statistically significant difference between bacterial loads: ****p < 0.0001, ***p < 0.001. **p < 0.01, *p < 0.05.

Although they all contain DAP-type PGNs, vegetative forms of *Bacilli* (*Bc* or *B. subtilis*) induced a weaker and delayed Imd pathway activation compared to *Ecc15* and spores (Fig 3 and Table 1). This suggests that the DAP-type PGN fragments released by vegetative cells of the *Bacillus* genus may differ in nature and/or quantity from those released by vegetative *Ecc15* or spores. We therefore compared the levels of *DptA* activation after injection of PGN extracts obtained from *Bc* 14579 spore exudates, from vegetative *Bc* 14579 membranes or from *Ecc15* membranes (Fig 5E). Interestingly, PGN fragments from *Bc* 14579 spore exudates were more potent *DptA* inducer than PGN extracts from vegetative form of *Bc* 14579 (compared à equivalent doses -10 ng - in Fig 5E). The level of *DptA* expression was even close to the level reached with 10 ng of *Ecc15* PGN extracts. PGNs extracts from vegetative cells were then digested with Mutanolysin. Interestingly, *Ecc15* Mutanolysin-treated PGNs elicited a weaker *DptA* activation compared to *Ecc15* untreated PGNs. Moreover, the levels of *DptA* induction by *Ecc15* Mutanolysin-treated PGNs were similar to those of *Bc* 14579 untreated PGNs (compared the 35 ng doses in Fig 5E). Importantly, the capacity of *Bc* 14579 PGNs to stimulate the immune response was not affected by Mutanolysin treatment. Hence, our data show that during germination, spores release PGN fragments that are better activators of the systemic innate immune response than those released from vegetative *Bc*. Collectively, this indicates that the structural nature and/or the size of DAP-type PGN fragments derived from the cell wall of Gram-negative *Ecc15*, Gram-positive *Bc* 14579 or spore exudates influence their immunogenic potential.

### Exudates from *Bc* spores limit the lethality induced by the vegetative forms

To confirm that PGN fragments released during *Bc* spore germination were endowed of a strong immunostimulatory activity, we co-nanoinjected two different amounts (5 CFUs and 10 CFUs) of *Bc* 14579 vegetative cells along with 10ng of spore exudates prepared from the same strain. Co-nanoinjection of *Bc* and exudates improved significantly fly survival compared to nanoinjection of bacteria alone (Fig 6A). These results were confirmed by RT-qPCR with a strong activation of *DptA* following injection of exudate alone or co-nanoinjection of exudate and *Bc* vegetative cells compared to injection of vegetative cells alone (Fig 6B). Together, our data indicate that the lethality observed following infection by *Bc* vegetative cells is partly due to the weak immunostimulatory capacity of their PGN fragments, in contrast to the better immunostimulatory capacity of PGN fragments from spore exudate.

**Figure 6.**
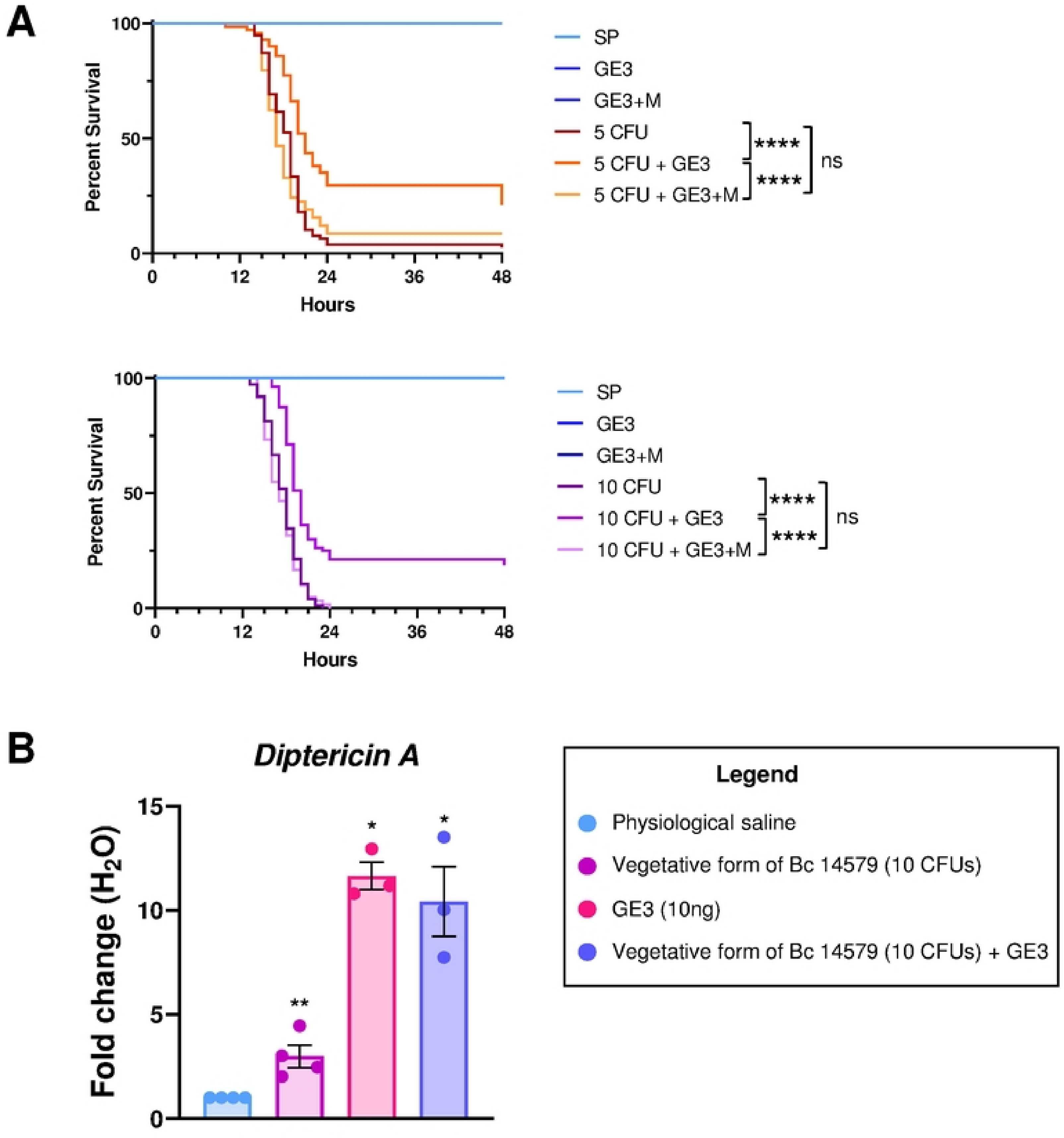
Effect of co-injection of *Bc* 14579 vegetative cells and *Bc* 14579 spore exudate. **A**) Survival curves following nanoinjection of physiological saline (SP), exudates collected 3 hours after the addition of germinants not treated (GE3) or treated with Mutanolysin (GE3+M), or *Bc* 14579 vegetative cells (at 5 CFUs or 10 CFUs per *Drosophila*). *Bc* 14579 vegetative cells are also co-nanoinjected with GE3 or GE3+M. Three replicates were performed for each condition, with a total of 60 individuals. **B**) Expression of *Diptericin A* 6 h after nanoinjection of 10 CFU of vegetative *Bc* 14579 or GE23 (10 ng), or co-nanoinjection of 10 CFUs of vegetative *Bc* 14579 with GE3 (10 ng). P-values for comparisons of survival curves were calculated using the Gehan-Breslow-Wilcoxon test. A non-parametric t-test was used for the RT-qPCR data. Asterisks indicate a statistically significant difference between bacterial loads: ****p < 0.0001, ***p < 0.001. **p < 0.01, *p < 0.05.

## DISCUSSION

In this study, we demonstrated that the *Bc* spore-forming bacteria exhibit different behavior during systemic infection depending on whether the bacteria are in a sporulated or vegetative form (Fig 7). The humoral innate immune response plays a key role in regulating bacterial load during both types of infection. However, it is insufficient to prevent mortality during infection with the vegetative form, which is more lethal than the spore form at equivalent bacterial doses. We further demonstrate that the vegetative form triggers a weaker immune response than the spore form and show that the cell wall composition of the bacteria directly influences the strength of the immune response, ultimately determining the fate of the infected individual.

**Figure 7.**
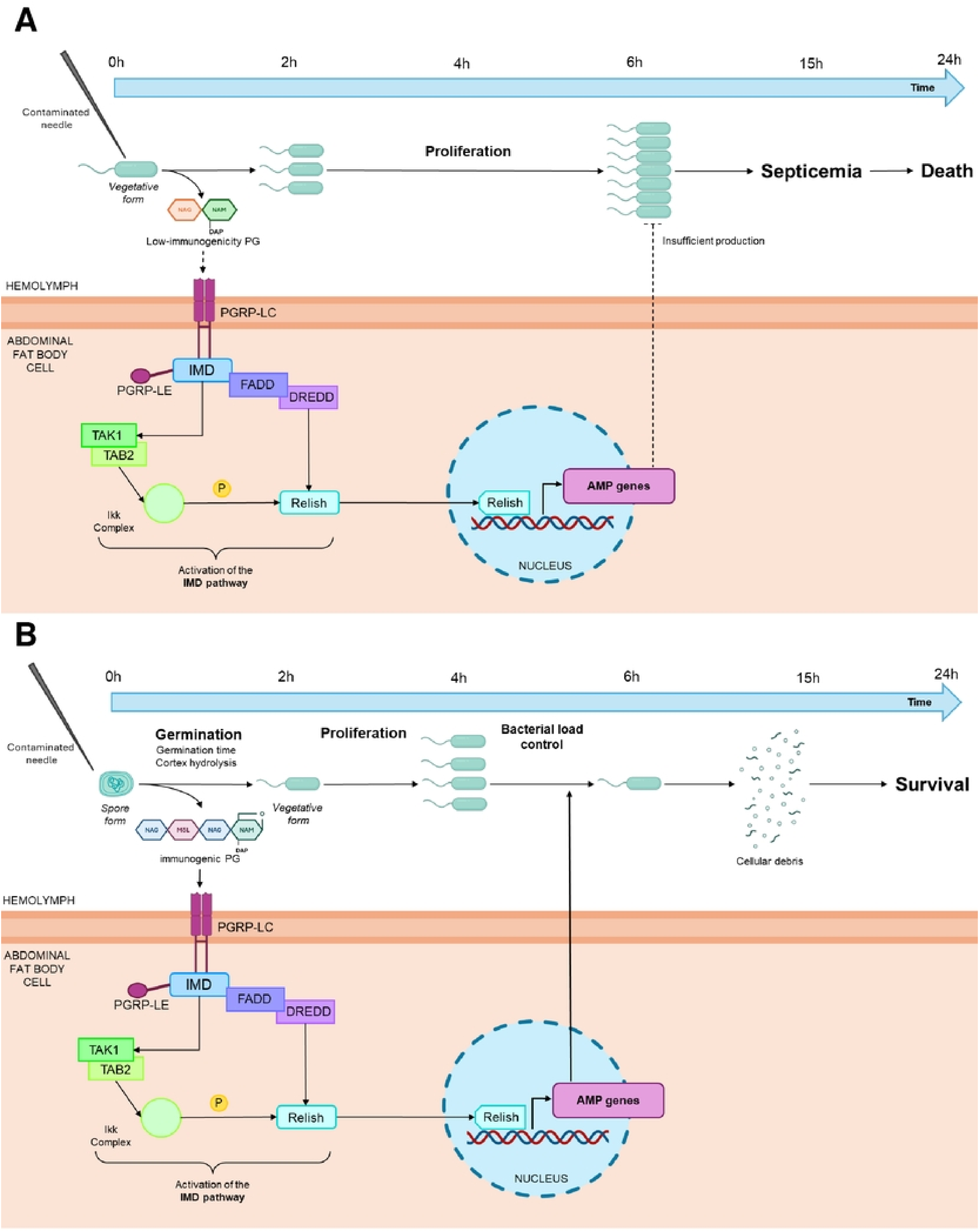
Schematic representation of the proposed mechanisms underlying systemic bacterial infection in *Drosophila melanogaster* by *Bc*. **A**) Following septic injury, vegetative bacteria enter the haemolymph and rapidly proliferate within the host. The immune system is only weakly activated by the bacteria and fails to control the rising bacterial load. **B**) In contrast, the *Bc* spores requires a germination step before proliferation in the haemolymph. During this period, the germinating bacterium releases immunogenic PGs into the environment, derived from the degradation of its cortex, which can activate the Imd pathway. Triggering this immune response enables the fruit fly to control the bacterial load. Consequently, mortality associated with the *Bc* spore infection is lower than that associated with the vegetative form at equivalent infecting bacterial doses.

### Anhydromuropeptides are more potent Imd pathway inducers

During bacterial proliferation or membrane recycling, the small PGN fragments released in the environment, called muropeptides, correspond, at minima, to a disaccharide unit of NAG-NAM <u>to</u> which a peptide stem is attached to the NAG (Bern et al., 2017; Patel et al., 2021). In Gram-negative bacteria, bacterial lytic transglycosylases, which are involved in PGN recycling, synthesis or hydrolysis, can add an anhydrobond on the terminal NAM to generate an anhydromuropeptide also called Tracheal CytoToxin (TCT) (Cookson et al., 1989; Johnson et al., 2013; Kawasaki et al., 2008; Rosenthal et al., 1987). TCT is known to be a potent immune inducer in both *Drosophila* and mammals (Gendrin et al., 2009; Kaneko et al., 2004; Magalhaes et al., 2005; Rickert et al., 2026; Zaidman-Rémy et al., 2006). Interestingly, 3.71% of PGN fragments released by the Gram-negative *E. coli* possess an anhydrobond while only 0.4% of PGN fragments released by vegetative cells of *B. subtilis* is modified by an anhydrobond (Atrih et al., 1999a; Glauner et al., 1988). Anhydrobonds are even more abundant in *Ecc15* than in *E coli* (Fioriti et al., 2024). Our data are consistent with previous observations noting that the vegetative forms of *Bacilli* or purified PGN fragments activate the Imd pathway to a lesser extent than Gram-negative bacteria (Attieh et al., 2020; Basset et al., 2000; Gendrin et al., 2009; Leulier et al., 2003; Stenbak et al., 2004; Zaidman-Rémy et al., 2006). Therefore, the amount of anhydrobonds present in the different types of PGN could explain the difference in activation of the immune pathway. An alternative non-exclusive explanation could be that cleaving large polysaccharide muropeptides (modified or not by an anhydrobond) into smallest ones also affects the immune potency of muropeptides, as previously suggested (Leulier et al., 2003; Stenbak et al., 2004). Mutanolysin treatment is used to cleave large polysaccharide muropeptides into disaccharide muropeptides but without adding an anhydrobonds on the NAM (Rady and Mesnage, 2024). This treatment is known to abolish the immune potency of PGN fragments (Lichtman et al., 1992; Stenbak et al., 2004). Our data using *Ecc15* Mutanolysin-treated PGN extracts (Fig 5) support this hypothesis. Indeed, Mutanolysin treatment should not alter the proportion of anhydro-modified NAMs but the size of muropeptides. Therefore, both the anhydro modification of the NAM and the size of muropeptides are likely important to fully induce the Imd pathway. Surprisingly, Mutanolysin-treatment of PGN fragments purified from vegetative *Bc* cells does not affect their already weakest immunogenicity. These data suggest that vegetative *Bc* muropeptides are both less polymerized and less modified by an anhydrobond than those from Gram-negative bacteria (Fig 7A).

In contrast, our data demonstrate that PGN fragments released by the *Bc* spores display an immune potency similar to that of PGN fragments from Gram-negative bacteria. In agreement, it has been observed that the proportion of anhydromuropeptides could reach 6.7% and even 18.8% of the total muropeptides present in spore exudates from *B. megaterium* and *B. subtilis*, respectively (Atrih et al., 1999b; Atrih et al., 1998). A large proportion of (anhydro-) tetra- and hexa-saccharide muropeptides has also been observed in *B. subtilis* spore exudates (Atrih et al., 1999b; Atrih et al., 1996; Atrih et al., 1998). Our data, which show that treating spore exudates with Mutanolysin abolishes the immune potency of PGN fragments, support the hypothesis that both the disaccharide polymers and the anhydro modification of NAM are essential for full activation of the immune response (Fig 7B).

PGRP-LC, the receptor for the Imd pathway, interacts with Gram-negative PGN via the peptide stem. Although the receptor specifically recognizes the DAP residue, the glycan chain also contributes to PGRP-LC mediated recognition of PGN and helps position the PGN within the binding site (Stenbak et al., 2004). A subtle feature of spore PGNs does not appear to affect this binding. Indeed, the glycan chain structure of the PGN released during spore germination is composed of NAG and NAM, with a muramic acid modified by a δ-lactam (MδL) at every second disaccharide unit (Atrih et al., 1996; Warth and Strominger, 1969). The presence of these MδL does not seem to prevent the interaction between PGRP-LC and PGN.

### Bacterial form and immune response in *Bacillus cereus* infections

During *Bc* infection, innate immunity is activated differentially depending on the form of the bacteria infecting the host. The vegetative form elicits only a weak immune response due to the PGN composition of its cell membrane and can therefore proliferate very rapidly at the same time. Finally, the range of toxins produced by the different strains also participates to their virulence, as illustrated by the absence of a functional Hbl toxin in the non-fatal *Bc* S28 strain compared to the fatal *Bc* S48 (Chevalier et al., 2026). Taken together, these three aspects may explain why the host becomes overwhelmed by the infection with vegetative cells and fails to control the bacterial load.

In contrast, mortality associated with spore infection is lower. Spores are the dormant form of the bacteria, and they must germinate before they can proliferate. This creates a lag period between the introduction of bacteria as spores and their transformation into the metabolically active vegetative form capable of producing virulence factors. This delay provides time for the host immune response to be activated. Moreover, spore cortex hydrolysis releases highly immunogenic PGN into the environment. Together, these two aspects can explain why the Imd pathway is strongly activated under these infection conditions, sustaining host survival.

We showed that the Imd pathway is essential for controlling systemic infections caused by *Bc* while the Toll pathway appears dispensable. Importantly, the Imd pathway is protecting the organism against *Bc* infections even when the vegetative form is involved. Although this bacterial form triggers the Imd pathway only weakly, the absence of the pathway leads to increased fly mortality. Co-nanoinjection experiments involving *Bc* and germination exudates confirmed these observations. Greater activation of the Imd pathway by spore exudates promotes the survival of the host infected by vegetative form. This observation highlights the crucial importance of the innate immunity during systemic *Bc* infection.

Bloodstream infections caused by the *Bc* group have been reported associated with high mortality rates exceeding 30% in premature newborns (Lotte et al., 2022). Given the prolonged environmental persistence of the bacteria in its spore form, it is likely that this contribute to nosocomial infections. However, to our best knowledge, no previous study to date has compared the mortality rates induced by spores versus vegetative cells. In our experimental model, infections involving *Bc* spores are associated with a higher survival rate than those involving vegetative forms. According to our research, two potential strategies emerge to enhance patient conditions. On one hand, rapid identification of *Bc* in bloodstream infections could facilitate timely initiation of appropriate antimicrobial treatment during the bacterial germination phase and before bacteria highly proliferate. On the other hand, spore exudates could be a promising immune stimulator, helping the patient to overcome the infection. However, this requires analyzing and comparing the spore exudate content of a large number of *Bc* strains to accurately identify the muropeptide(s) with the strongest immunostimulatory activity, together with rigorous assessment of their safety and protective efficacy.

## MATERIAL AND METHODS

### Bacterial strains

Ten strains were used in this study, 7 of which belonged to the *Bacillus cereus* group, plus *Bacillus subtilis* 168 (a non-pathogenic commensal/probiotic sporulating *Bacillus*), *Pectobacterium carotovorum* (*Ecc15* - a Gram-negative control) and *Enterococcus faecalis* (*E. faecalsis* - a Gram-positive control). The characteristics and origins of the different strains are described in Table S1.

### Spore production

The bacteria were cultured on LB agar plates for 24 hours at 30 °C before being inoculated liberally onto casein tryptone hydrolysate (HCT) plates with 0.3% glucose and incubated for 7 to 15 days at 30°C. After confirming the quality of sporulation by phase-contrast microscopy, bacteria were collected and resuspended in 20 mL of cold 0.15% NaCl solution, then heat-treated at 70 °C for 20 minutes to eliminate any residual vegetative cells. Spores were washed three times: once with 0.15% NaCl and twice with sterile distilled water. The bacterial suspension was then divided into 1 mL aliquots, centrifuged for 10 min at 12,900 × g at 4 °C, and frozen at −20 °C for a minimum of 48 h. Spores were then lyophilized for 26 h using a freeze-dryer (model Alpha 2-4 LSC plus freeze-dryer) before being stored at −20 °C. The number of colony-forming units (CFU)/mL of each preparation was determined after serial dilution and enumeration on LB-agar plates, from at least two frozen aliquots.

### Production of vegetative bacteria

Bacteria were spread onto LB-agar plates and incubated overnight at 30°C. A single colony was then picked and cultured for 6 hours in 5 mL of LB under agitation at 180 rpm and 30°C. 35 mL of LB were added to the culture before further agitation overnight at 30°C. The following morning, the OD of the culture was measured to estimate bacterial growth before distributing the bacterial culture into centrifuge tubes. The samples were centrifuged at 6800 g for 15 min at 4°C. The supernatant was discarded, and the pellet resuspended in a volume of sterile demineralized water, previously calculated from the OD measurement, to obtain a bacterial solution with a concentration of 1 x 10⁸ CFU/mL.

### Synchronization of sporulation and preparation of spore exudates

To synchronize spore germination, the lyophilized spore pellet (an average of 1.2 10^8^ CFUs) was activated by resuspension in sterile water and heated at 70°C for 15 min. The bacterial suspension was then cooled on ice for 10 min before being centrifuged at 5500 g at 4°C for 5 min. Once the supernatant had been removed, the pellet was resuspended in 10 mL of Tris-HCl (30 mM, pH 7,4) along with two germination agents: 1 ml of 0.2µm filtered 1 M L-Alanine solution (final concentration: 100 mM) and 1 ml of inosine solution (1 mM) (Kwon et al., 2022). The spores were then incubated at 30°C under 180 rpm agitation. Spore germination was checked under a phase-contrast microscope (S7A and B Figs) (Ribis and Shen, 2023) and by monitoring the OD_600_ drop (S7C Fig) (Ūstok et al., 2014). The spore supernatant was collected (1ml fraction) at different time points after the addition of the germination agents and filtered on a 0.2 µm syringe filter (cellulose acetate 0.2 µm 30 mm) to remove spores before being lyophilized and frozen at -20°C. For the enzymatic treatment, 1mL of filtered spore exudate was treated by adding 30 µl of Mutanolysin (Sigma-Aldrich SAE0092) at 1 mg/ml. The reaction lasts approximately 15 h at 37°C, then, the enzyme was inactivated by boiling the sample for 5 min. To determine the amount of PGN, the tubes were tared empty and then weighed after lyophilization. We also subtracted the mass of the buffer, estimated from lyophilized buffer alone. The lyophilized pellet was resuspended in physiological saline to normalize the concentration at 1.4 mg/mL of PGN. The absence of spores was controlled by plating an aliquot on LB agar and the innocuousness of the purified exudates was assessed by monitoring fly survival after injection (S7D Fig).

### Production peptidoglycan-enriched extracts from vegetative bacteria

The production of PGN extracts has been adapted from (Bonis et al., 2012). For each strain, bacteria were spread onto LB-agar plates and incubated overnight at 30°C. A single colony was picked and cultured overnight in 10 mL of LB. This culture was supplemented with 400 mL of LB and incubated at 30°C for 24 hours until the culture reaches an OD_600nm_ of 0.6. After cooling for 15 minutes on ice, the culture was centrifuged for 20 minutes at 4100g at 4°C. After centrifugation, the pellet was boiled in 4% SDS before being centrifuged several times at 200,000 g to wash the SDS. The complete absence of SDS was checked using methylene blue (Hayashi, 1975). The pellet of peptidoglycan extracts was then lyophilized using a freeze-dryer (model Alpha 2-4 LSCplus freeze-dryer). To determine the amount of PGN, the tubes were tared empty and then weighed after lyophilization. The lyophilized pellet was resuspended in physiological saline to normalize the concentration at 5mg/mL of PGN. Before every use and treatment with Mutanolysin, samples were sonicated 3 times during 15 sec.

### Drosophila melanogaster breeding

Flies were reared on a standardized nutrient medium (0.8% agar, 2.5% sugar, 8% corn flour, 2% yeast, and 0.2% Tegostep (Nawrot-Esposito et al., 2020) at 25°C with a 12-hour light/12-hour dark cycle. The origin of the *Drosophila* lines used in this study is listed in Table S2.

### Needling protocol, calibration and bacterial load enumeration

Needle pricks were performed on non-virgin female *Drosophila* aged 5 to 6 days. Flies were anesthetized using a CO₂ pad. A 0.10 mm diameter needle was dipped in the bacterial solution before the contaminated tip of the needle was inserted 0.1 cm below the wing hinge, at the level of the thorax. The quantity of bacteria infecting flies was calibrated based on the bacterial load of the initial bacterial solution (S1 Fig). For this purpose, *Drosophila* flies were transferred right after pricking to Eppendorf tubes containing 100 µL of sterile water, crushed with a pestle and then spread onto an LB agar plate, which was incubated overnight at 30°C. The CFU count was recorded the following day. The number of *Drosophila* transferred into each tube depends on the amount of bacteria injected. Thus, when 1000 CFU are injected, each *Drosophila* is individually calibrated. For 100 CFU, 3 *Drosophila* are grouped together, and for 10 CFU or less, 5 *Drosophila* are calibrated together in the same tube. For each amount (CFU) of the different bacterial species indicated in the text, we selected the corresponding dilution determined in S1 Fig. This same calibration method was used to quantify the bacterial load at different time points of post-infection. Note that the number of individuals analyzed was reduced at 24 hours owing to observed mortality

### Nanoinjection

PGN fragments from spores and vegetative bacteria were inoculated into *Drosophila* by nanoinjection into the thorax at the wing hinge using the Nanoject II (Drummond). Approximately 10 ng of spore PGN or 35ng of vegetative cell PGN in a volume of 13.8 nL were injected into each *Drosophila*. Nanoinjection allowed for the precise inoculation of spore exudate, peptidoglycans from vegetative bacteria or co-nanoinjection of bacteria and exudate. To ensure the injection was successful, 0.05% of a blue die food (erioglaucine) was mixed with the injected solution. We checked that the pricking as well as 0.05% of erioglaucine had no effect on *Drosophila* mortality or activation of the immune response (S4B-D Fig).

### Survival

Monitoring of post-infection mortality (needle prick or nanoinjection) was performed on wild-type (WT), *w^1118^* isogenic and immune-deficient *Drosophila* strains. After pricking or nanoinjection, infected flies were placed in 24-well plates filled with standard *Drosophila* nutrient medium at 22°C. Fly survival were monitored for 48 hours. During the first 24 hours, the flies were filmed every hour using a Zeiss AxioZoom V16 Macroscope in order to obtain a very precise timing of mortality.

### Monitoring immune pathway activation using fluorescent reporters

*Drosophila* infections were performed by needle prick or nanoinjection. Flies were then transferred into tubes containing nutrient medium. At 4h, 24h and 48h post-infection, the same individuals were imaged using a fluorescent Zeiss AxioZoom V16 Macroscope. The captured images were analyzed using ZEN® software (Zeiss). The fly abdomen was individually outlined to determine the fluorescence intensity average of the whole abdomen (S4A Fig).

### RTqPCR

At least three bio-replicates of 20 flies each were generated independently for each condition. At 6 and 15 hours post-infection, total RNAs from dissected *Drosophila* abdomens were extracted using the RNeasy Lipid Tissue Mini Kit QIAGEN. RNA concentration was assessed using a NanoDrop 2000 (Thermo Scientific™). 250 ng of extracted RNAs were reverse transcribed to cDNA using Qscript™. Real-time PCR were performed on a Bio-Rad machine in a final volume of 10 µl using the EvaGreen kit. Three technical replicates were performed for each experiment. Relative expression data were normalized to RP49 and Dp1 housekeeping genes. All results were analyzed by normalizing the expression level of each gene to a geometric mean of the two reference genes, as well as integrating the technical replicates and amplification efficiencies and associated errors (primer sequences are listed in Table S3).

### Statistical Analyses

Statistical analyses of survival were performed using GraphPad Prism v.8.02, Rstudio (version 4.5.2) or Microscoft Excel. The Mantel-Cox test was used for survival. For the fluorescence ratios, one-way ANOVA test with multiple comparisons was performed and for the RTqPCR analyses, non-parametric t-test was used. Significance is indicated in the figure captions. * p ≤ 0,05, ** p ≤ 0,01, *** p ≤ 0,001, **** p ≤ 0,001, ns = not significant.

## ACKNOWLEDGEMENTS

We are grateful to all members of the PHYBAC and DEB teams at the Institut Sophia Agrobiotech for fruitful discussions. A special thank to Margaux Launay for her help during her Master’s internship. We also would like to thank Renata Matos, Anna Zaidman-Rémy, Véronique Broussolle and Emmanuel Taillebourg for their advice and suggestions. We are also grateful to Julie Soltys and Olivier Pierre from the microscopy platform at the Sophia Agrobiotech Institute for their helpful assistance.

